# Novel method to detect human autoantibodies: lipid-based biosensing for AAVEs

**DOI:** 10.64898/2026.12.10.772904

**Authors:** Beatrice Barletti, Nicoló Paracini, Giovanna Fragneto, Isabelle Vilgrain, Bruce Cornell, Marco Maccarini, Donald K. Martin

**Affiliations:** Université Grenoble-Alpes, CNRS, Grenoble INP, LMGP-UMR 5628, 38000 Grenoble, France; Institut Laue-Langevin, 38042 Grenoble, France; Department of Pharmacy, Faculty of Health and Medical Sciences, University of Copenhagen, 2100 Copenhagen, Denmark; European Spallation Source ERIC, P.O. Box 176, SE-221 00, Lund, Sweden; Université Grenoble Alpes, INSERM U13, CEA-IRIG; BGE-Biomics, 38000 Grenoble; Surgical Diagnostics Pty Ltd, 2069, Roseville NSW, Australia

**Keywords:** biosensor, autoantibodies, glycosylation, electrochemical impedance spectroscopy, membrane conductance

## Abstract

The detection of circulating autoantibodies in autoimmune diseases currently relies on immunofluorescence and ELISA-based assays, which require centralized laboratory infrastructure and are not readily adaptable to rapid or portable analysis. Here, we report a proof-of-concept analytical microdevice comprising an ion channel switch biosensor (ICSB) based on gramicidin A channels incorporated in a tethered bilayer lipid membrane (tBLM) and monitored by electrochemical impedance spectroscopy to detect changes in membrane conductance. The microdevice was adapted to detect an autoantibody associated with autoimmune vascular disorders by immobilizing its antigen, soluble VE-cadherin (sVE), on the outer leaflet of the tBLM through glycan-directed hydrazide chemistry and biotin–streptavidin coupling. In the absence of antibody, outer leaflet antigen-functionalized gramicidin monomers remain mobile and dimerize with immobilized gramicidin monomers in the opposing inner leaflet, enabling ion conduction. In the presence of antibody, cross-linking causes the outer leaflet mobile channels to form pairs, reducing the conduction per dimerization event by 50% and thus decreasing the membrane conductance. Our results demonstrate the detection of autoantibodies using a direct, label-free electrical biosensor based on a biomimetic membrane architecture. Our approach provides a generalizable strategy for other glycosylated antigens, which opens the way for rapid, miniaturized, and portable autoantibody detection for autoimmune disease diagnostic and treatment monitoring.

## Introduction

The detection of autoantibodies is central to the diagnosis and monitoring of immune-mediated diseases in humans(1, 2). Traditional methods used in this field tipically include enzyme-linked immunosorbent assays (ELISA)(3), Western blots and multiplex analyte immunoassays. However, biosensors technologies are rapidly emerging as being more convenient, faster and less expensive(4). One example is surface plasmon resonance (SPR), which enables the direct monitoring and kinetic characterization of autoantibody recognition without the need for secondary labels(4). A serious limitation for the application of SPR to human diagnostics is its dependence on sensitive optical detection, which is unable to be used with biological samples such as blood. Here we present the development of an innovative, label-free, method for autoantibody detection that will complement existing laboratory assays. The approach yields responses in minutes and is able to be miniaturized, making it ideal for application in human point of care diagnostics of low volumes of biological samples including blood, serum or urine.

In the present report, an ion-channel-switch biosensor (ICSB) is devised in which analogues of bacterial ion channel gramicidin are dispersed into synthetic tethered lipid bilayers creating a transduction mechanism that converts molecular binding events into changes in ion currents across the membrane(5). The mechanism relies on gramicidin’s native cross-leaflet coupling, where monomers in opposite leaflets dimerize to form conducting channels, and ligand binding impairs conduction by restricting pairing of outer- and inner-leaflet monomers (6, 7). When an antibody binds to a pair of mobile ion channels on the outer leaflet of the bilayer it reduces by half the potential conduction arising from those two channels. By measuring the rate of conduction decrease following the addition of an antibody to the biosensor a quantitative measure is obtained of the kinetics of its binding to its target. The tBLM used in the biosensor also provides a stable biomimetic environment for antigen presentation and epitope accessibility.

In this study, we present a unique architecture to attach a protein target antigen to a gramicidin ion channel and then use the ion channel switch mechanism to demonstrate a proof-of-concept analytical microdevice for the electrical detection of circulating autoantibodies. In this model system, we employed a target antigen comprising soluble vascular endothelial cadherin (sVE), a glycosylated extracellular fragment of VE-cadherin(8–10), together with its specific antibody (BV9). Autoantibodies against VE-cadherin (AAVEs) have been reported in autoimmune diseases, including Behçet disease, supporting its relevance as clinically meaningful targets for autoimmune diagnostics(11). To attach the sVE to the gramicidin we employed a streptavidin-biotin bridge. A novel step in making the bridge was to exploit the glycan moieties of sVE as a site-selective biotin binding site for hydrazide-mediated functionalization. Following the saturation of a tBLM surface containing biotinylated gramicidin channels with streptavidin the membrane was rinsed with PBS and the biotinylated sVE was added, causing it to bind to the unoccupied sites on the streptavidin. A key property of the use of streptavidin in this manner is that sterically, only one pair of biotin binding sites are accessible to 5X-linked biotinylated channels. This provides a convenient tool for decorating the ion channels with biotinylated peptides or proteins. This membrane-based architecture enables label-free antibody recognition to be transduced directly into an electrical conductance response and establish a generalizable strategy for integrating glycosylated antigens into a biomimetic membrane-based microdevice.

## Results and discussion

To functionalize the antigen sVE, we used hydrazide chemistry. This involved oxidizing the carbohydrate moieties at the glycosylation sites on sVE with sodium metaperiodate for 25 minutes at 4°C in the dark, producing reactive aldehyde groups. These were subsequently conjugated with hydrazide–*PEG*_6_–biotin for two hours in the dark, yielding biotinylated sVE (Figure 1). The *PEG*_6_ spacer was selected to provide an appropriate linker length and improve solubility.

**Fig. 1.**
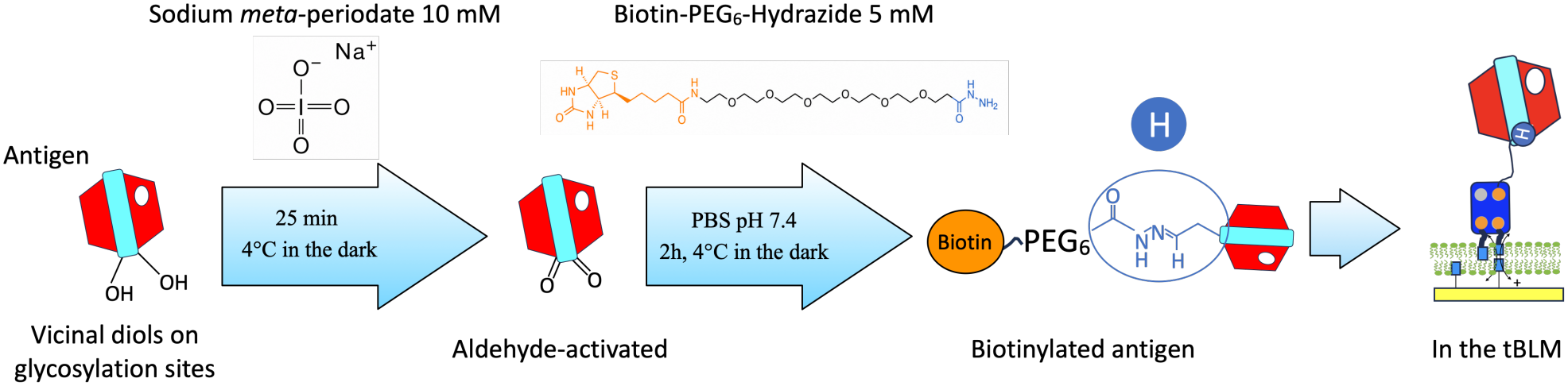
Glycan-directed biotinylation and streptavidin-mediated incorporation of soluble VE-cadherin (sVE) into a tethered bilayer lipid membrane. The red cartoon represents sVE and the cyan stripe its glycosylated region containing vicinal diols. These groups were oxidized with 10 mM sodium meta-periodate to generate aldehyde groups. The aldehyde-activated sVE was incubated with 5 mM hydrazide–*PEG*_6_ –biotin in PBS pH 7.4, introducing biotin through hydrazide–aldehyde coupling. Streptavidin (SA) is represented by the blue square; gray circles denote unoccupied biotin-binding sites and orange circles denote biotin-bound sites. The resulting biotinylated sVE was incorporated into the tBLM through the SA bridge to biotinylated gramicidin. The final panel provides a schematic representation of how the biotinylated antigen is linked to the tBLM system via biotin-SA binding, showing the antigen-streptavidin-membrane assembly.

The tBLMs were assembled following established procedures incorporating gramicidin monomers linked to biotin via a five amino capryl linker (5X) within the outer leaflet (gA5XB) (6). Membrane conductance was continuously measured in real time by electrochemical impedance spectroscopy (EIS) throughout the assay. Following membrane stabilization, 1 nM streptavidin (SA) was introduced to bind exposed biotin groups on neighboring outer-leaflet gA5XB monomers. SA binding forms pairs of outer leaflet channels reducing the number of conductive dimers they can form by 50% thereby decreasing the membrane conductance. Once the streptavidin-biotin binding has reached an end point the outward biotin-binding sites of membrane-associated SA provide a molecular bridge for subsequent immobilization of biotinylated sVE.

SA addition produced a conductance (*G*_*m*_) decrease of approximately 36% within the first 1000 s (Figure 2A). Although the main figure displays the initial 1000 s to emphasize the rapid onset of the conductance response, each membrane was allowed to equilibrate before the subsequent assay step. Under these conditions, *G*_*m*_ continued to decrease and reached a stable reduction of approximately 50% after approximately 3000 s. This response confirms the incorporation of functional gramicidin channels and establishes SA-mediated coupling at single sites on the sVE as the basis for biotinylated antigen immobilization.

**Fig. 2.**
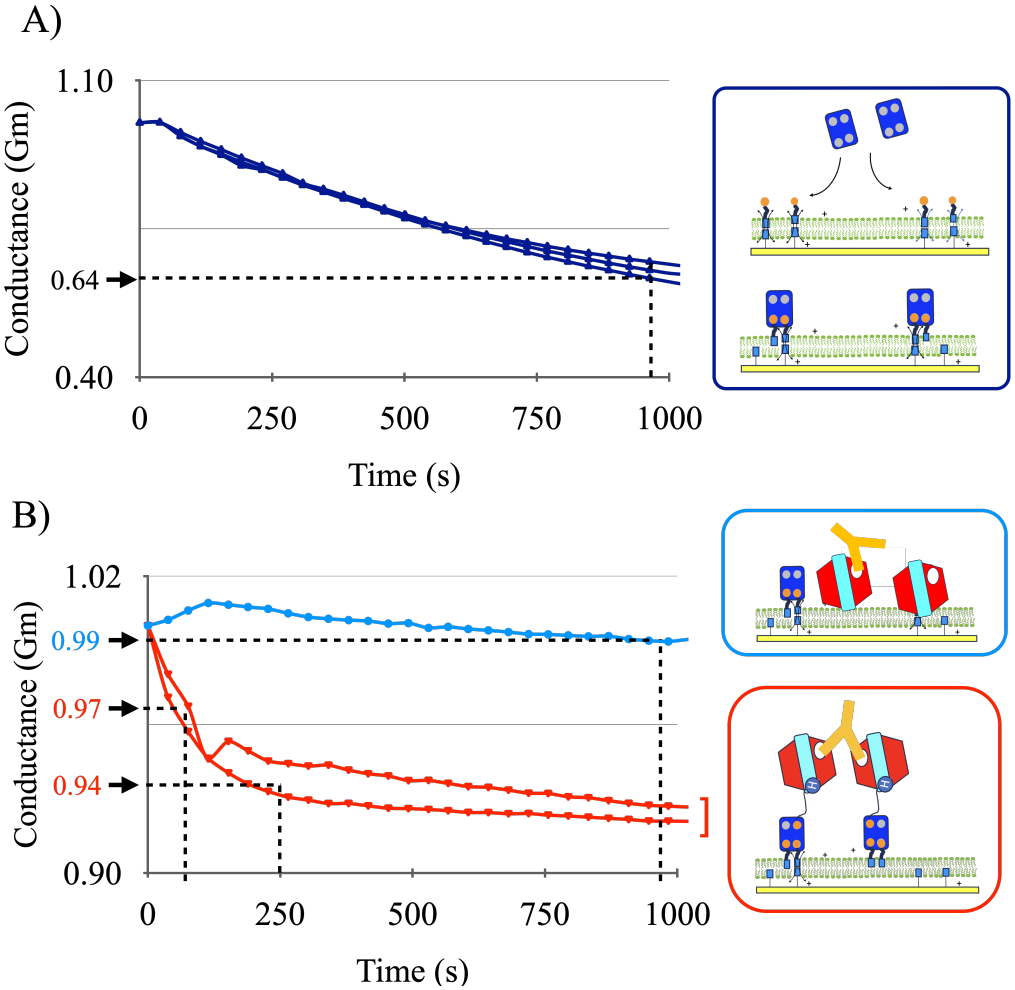
Sequential assembly and electrical operation of the microdevice. Normalized membrane conductance (*G*_*m*_) as a function of time during streptavidin (SA) addition (**A**) and subsequent addition of anti-sVE antibody for antigen recognition (**B**). Schematics indicate the membrane configuration associated with each trace. In panel B, red traces denote the working biosensor containing biotinylated sVE immobilized through the biotin-SA bridge, whereas blue traces denote control membranes containing non-biotinylated sVE. The displayed 1000-s time window highlights the rapid onset of the antibody-induced conductance response; measurements were continued until the conductance reached a stable value.

Biotinylated sVE (10 nM) was subsequently immobilized through the remaining biotin-binding sites of membrane-associated SA.

Biosensor functionality was assessed by adding 15 nM of the sVE-specific antibody. A conductance decrease was observed only for membranes functionalized with biotinylated sVE (Figure 2C, red traces), demonstrating that antibody recognition was electrically transduced only when the antigen was immobilized through the biotin-SA bridge. A clear conductance decrease was evident within 100 s after antibody addition (approximately 3%), became more pronounced over approximately 250 s (approximately 6%), and reached a stable conductance reduction of approximately 10% after approximately 4000 s. By contrast, control membranes containing non-biotinylated sVE showed no substantial conductance decrease (Figure 2C, blue traces). Only a small transient decrease of approximately 1% was observed at 1000 s, after which conductance returned to its initial value during the extended recording period. Comparison with non-biotinylated sVE controls confirmed that glycan-directed hydrazide biotinylation was required for defined antigen incorporation through the biotin-SA linkage while limiting nonspecific interactions with the membrane interface (see Supporting Information).

The selective decrease in conductance observed only for the biotinylated-sVE sensor is consistent with antibody-mediated crosslinking of membrane-bound antigen, which, as at the SA-binding step, halves the number of conductive dimers that can form across the membrane from those mobile complexes. Thus, glycan-directed biotinylation and SA-mediated antigen immobilization enabled specific antibody recognition to be converted into a rapid, label-free electrical signal. Together, these results demonstrate the successful operation of the ICSB microdevice for specific detection of an sVE-directed antibody.

## Conclusion

We developed a biomembrane-based microdevice for label-free electrical detection of specific antibody recognition. Glycan-directed hydrazide biotinylation enabled site-selective functionalization and tBLM incorporation of the glycosylated antigen sVE, transducing antibody recognition into a membrane-conductance response. More broadly, this chemistry provides a general strategy for integrating glycosylated antigens, including desmogleins and BP180/type XVII collagen implicated in autoimmune blistering diseases(3), into membrane-based electrical sensing interfaces, thereby broadening their applicability to clinically relevant immunological targets.

The device combines a direct electrical readout with real-time monitoring, operation without secondary labels or enzymatic signal-development steps, and compatibility with microfluidic and miniaturized electrode formats. The rapid onset of the conductance response, evident on a seconds-to-minutes timescale following antibody addition, supports the development of compact technologies for circulating autoantibody detection and longitudinal monitoring. With further optimization of membrane preparation, performance in serum or plasma, and integration of portable readout electronics, this approach could support decentralized autoantibody testing in outpatient settings and, ultimately, patient-operated monitoring for follow-up of disease activity and treatment response in autoimmune-mediated diseases.

## Materials and Methods

Ion-channel-switch biosensors were assembled as tethered bilayer lipid membranes on gold electrodes in a six-channel microfluidic device (Surgical Diagnostics Pty Ltd, Australia) and monitored simultaneously by swept-frequency electrochemical impedance spectroscopy (TethaPod™). Membranes incorporated biotinylated gramicidin A and were sequentially exposed to streptavidin, biotinylated soluble vascular endothelial cadherin (sVE), and anti-sVE antibody. Membrane conductance (*G*_*m*_) was obtained by equivalent-circuit analysis of impedance spectra (TethaQuick™) and used as the sensor readout. Detailed procedures are provided in the Supporting Information.

## Author contributions

CRediT statements for the authors. B.B.: Investigation, Methodology, Writing – Original Draft; N.P., G.F., B.C., M.M., D.K.M.: Supervision, Funding acquisition; B.C.: Resources; B.B., I.V., B.C., M.M., D.K.M.: Writing – Review & Editing.

## Data availability

Materials, data, and associated protocols are available to readers in a public repository upon publication.

## ACKNOWLEDGEMENTS

We thank Jean-Pierre Alcaraz for advice on the purification of the antigen sVE. We acknowledge funding from InnovaXN (EU Horizon 2020 Marie Skłodowska-Curie grant 847439; InnovaXN-25-2020) to support B.B. The period of research for B.B. at Surgical Diagnostics Pty Ltd was funded by IDEX Université Grenoble Alpes. We thank Surgical Diagnostics Pty Ltd for providing the equipment and materials used in this study. For finalising this manuscript we acknowledge funding from the European Union under an ERC Advanced Grant (N° 101142533). Views and opinions expressed are however those of the authors only and do not necessarily reflect those of the European Union or European Research Council. Neither the European Union nor the granting authority can be held responsible for them.

## Notes

### Competing Interest Statement

The authors have declared no competing interest.

