## Supplementary information for "Novel method to detect human autoantibodies: lipid-based biosensing for AAVEs"

E-mail: don.martin@univ-grenoble-alpes.fr,marco.maccarini@univ-grenoble-alpes.fr

### Extended Materials and Methods

The chip cartridges and lipid mixture AM 215 for tBLM formation were provided by Surgical Diagnostic Pty Ltd (Roseville, Australia). The AM 215 mixture consists of a 70:30 molar ratio of diphytanyl ether phosphatidylcholine (DPEPC) and glycerol diphytanyl ether (GDPE), supplemented with biotinylated gramicidin A (gA5XB). Biotin-$PEG_6$-Hydrazide linker was purchased from BroadPharm®. Phosphate-buffered saline (PBS, pH 7.4) was prepared from tablets (Sigma-Aldrich, Germany), degassed by sonication, and filtered through 0.2 $\mu$m membranes. Protein concentration and buffer exchange were performed using centrifugal filter devices (10 kDa MWCO, Amicon Ultra-4). Human sVE was expressed and purified as previously described[1] with minor modifications.

#### Hydrazide-glycan functionalization of sVE

sVE was site-specifically functionalized via oxidation of carbohydrate moieties followed by hydrazide coupling. Protein was buffer-exchanged into 0.1 M sodium acetate (pH 5.0) prior to oxidation.

Glycans were oxidized using sodium meta-periodate (10 mM final concentration, 25 min, 4 °C, dark conditions) to generate reactive aldehyde groups. Excess oxidant was removed by centrifugal filtration, and the protein was exchanged into PBS (pH 7.4). Biotin–PEG6–hydrazide (5 mM final concentration) was then added and incubated for 2 h at 4 °C. The hydrazide group reacts with aldehydes on oxidized glycans to form stable hydrazone linkages, introducing a biotin tag via a PEG spacer. Excess reagent was removed by repeated buffer exchange. Biotinylated sVE was used at 10 nM for biosensing experiments. Anti-sVE monoclonal antibody was used at 15 nM.

#### Assembly of the analytical microdevice incorporating the ICSB

Ion channel switch biosensors were assembled in a microfluidic cartridge containing six independent gold electrodes (2.1 $mm^2$ each), enabling parallel measurements of tethered bilayer lipid membranes (tBLMs). Gold electrodes were functionalized with a self-assembled monolayer of tethering molecules (benzyl disulfide PEG-based lipids) dissolved in ethanol (400 µM). The lipid bilayer was formed by rapid solvent exchange using AM 215 lipid mixture (3 mM total lipid, including 50 nM gA5XB). After incubation (2 min), excess solvent was removed by PBS washing. The system was stabilized for 30 min prior to measurements, yielding stable tBLMs.

tBLMs incorporated biotinylated gramicidin A channels, enabling conductance-based detection through modulation of transmembrane dimerization. Sequential addition of streptavidin (used as a molecular bridge for subsequent antigen immobilization), biotinylated sVE (10 nM), and anti-sVE monoclonal antibody (15 nM) was performed while continuously recording impedance spectra. As part of assay optimization, we evaluated two streptavidin preconditioning concentrations (1 nM and 80 nM) prior to sVE immobilization. Both conditions supported gramicidin channel incorporation and subsequent binding of biotinylated sVE. Increasing the SA concentration altered the apparent kinetics of the conductance response but did not produce a proportionally larger final conductance decrease. This behavior is consistent with progressive binding of SA to biotinylated gramicidin monomers (gA5XB), which restricts channel mobility and pairing until a substantial fraction of the accessible gA5XB population is occupied. The 1 nM SA condition was selected for the main-text experiments because it provided the optimal antibody-induced response. All experiments were performed in three independent replicates using chips containing six parallel sensing units.

#### Electrochemical impedance spectroscopy

Impedance measurements were performed using a TethaPod™ swept-frequency impedance spectrometer (Surgical Diagnostics Pty Ltd, Australia). A 25 mV AC excitation signal was applied over a frequency range of 2 Hz to 5 kHz, and full spectra were recorded continuously. Impedance data were fitted using a pre-implemented equivalent circuit model (TethaQuick™ software), representing the electrolyte resistance, tether layer impedance (constant phase element), and membrane resistance and capacitance. Membrane conductance ($G_m$) and capacitance ($C_m$) were extracted directly from this model and used as indicators of ion-channel activity and membrane integrity. Control experiments were performed using non-biotinylated sVE to assess non-specific interactions and ensure signal specificity.

#### Kinetic analysis of membrane conductance

Normalized membrane conductance ($G_m$) traces were analyzed by nonlinear least-squares fitting in Python using SciPy. The fitted time constants describe apparent biosensor-response kinetics and should not be interpreted as direct antibody association rate constants. They may reflect coupled processes including molecular recognition, gramicidin mobility and dimerization, membrane reorganization, and instrumental response

##### Streptavidin-addition responses

For the streptavidin (SA)-addition step, traces acquired between 0 and 1500 s were fitted with a monoexponential decay model:

$$G_m(t) = G_\infty + A \exp\left(-\frac{t}{\tau_{\mathrm{mono}}}\right), \tag{1}$$

where $G_\infty$ is the asymptotic conductance, $A$ is the response amplitude, and $\tau_{\mathrm{mono}}$ is the apparent monoexponential response time constant. The 0–1500 s interval was selected to avoid a common later-time conductance discontinuity observed across the SA membrane traces.

A monoexponential model was used because SA binding to biotinylated membrane components is expected to restrict gramicidin mobility and reduce the probability of conductive dimer formation, producing one dominant observable conductance-response process. Although biexponential fits were evaluated, the additional component did not yield consistently stable or resolvable time constants. Monoexponential fitting was therefore used for comparison of SA responses.

For 1 nM SA, fitted $\tau_{\text{mono}}$ values were 990, 922, and 716 s, corresponding to $876 \pm 142$ s (mean $\pm$ SD, $n = 3$). For 80 nM SA, fitted values were 368, 234, and 376 s, corresponding to $326 \pm 80$ s (mean $\pm$ SD, $n = 3$). Thus, within this fitting window, increasing SA concentration was associated with a shorter apparent conductance-response time constant. Because the two conditions showed broadly similar final conductance decreases, these data suggest that SA concentration primarily influenced the apparent rate of conductance change rather than the final response amplitude.

##### Antibody-addition responses

Antibody-addition traces were analyzed over the 0–3000 s fitting interval using a biexponential model:

$$G_m(t) = G_\infty + A_{\text{fast}} \exp\left(-\frac{t}{\tau_{\text{fast}}}\right) + A_{\text{slow}} \exp\left(-\frac{t}{\tau_{\text{slow}}}\right), \tag{2}$$

where $\tau_{\text{fast}} < \tau_{\text{slow}}$ denote the apparent fast and slow response time constants. This model was evaluated because antibody recognition of membrane-presented sVE may involve multivalent binding or crosslinking together with membrane reorganization, potentially producing kinetically distinct apparent response phases. Monoexponential and biexponential fits were assessed by residual inspection and parameter stability. Fits were performed identically across conditions within each experimental step.

For membranes preconditioned with 1 nM SA, the fitted $\tau_{\text{fast}}$ values were 61 and 80 s, corresponding to $71 \pm 13$ s (mean $\pm$ SD, $n = 2$). For membranes preconditioned with 80 nM SA, fitted $\tau_{\text{fast}}$ values were 130 and 222 s, corresponding to $176 \pm 65$ s (mean $\pm$ SD, $n = 2$). Thus, the 1 nM SA condition showed a faster apparent early conductance response following antibody addition.

One possible explanation is that the higher SA concentration produced more extensive pre-existing crosslinking or confinement of outer-leaflet gA5XB monomers before antigen and antibody addition. This may have reduced the residual gramicidin mobility and conductance dynamic range available for the subsequent antibody-mediated response. This kinetic comparison was used to guide selection of the 1 nM SA condition as the optimal condition for the proof-of-concept experiments.

#### Validation of biotinylated sVE immobilization

To validate the antigen-immobilization strategy, biotinylated sVE (10 nM) was introduced to tBLMs preconditioned with streptavidin (SA), while non-biotinylated sVE (10 nM) was added to parallel tBLMs as a control. Biotinylated sVE binds to the remaining biotin-binding sites of membrane-associated SA, thereby anchoring the antigen to the tBLM through a defined biotin–SA linkage. In contrast, non-biotinylated sVE lacks this coupling mechanism and is not expected to become specifically associated with gA5XB-containing membrane complexes. Although SA retains two unoccupied biotin-binding sites after association with neighboring gA5XB monomers, membrane geometry and steric constraints are expected to favor binding of a single biotinylated sVE molecule per membrane-associated SA.

Following protein addition, biotinylated sVE produced only a slight increase in membrane conductance, whereas non-biotinylated sVE induced a pronounced decrease. The absence of a conductance decrease following biotinylated sVE addition is consistent with defined antigen immobilization through the biotin–SA bridge without substantial disruption of gramicidin channel pairing. Conversely, the conductance decrease induced by non-biotinylated sVE is consistent with a nonspecific, indirect interaction of free antigen with the membrane environment, potentially affecting membrane organization and/or gramicidin channel lifetime. This behavior agrees with previous observations that native sVE can interact directly with similar tBLM interfaces.[2] Hence, hydrazide-mediated biotinylation changes the mode of sVE association from a nonspecific membrane interaction to a defined SA-mediated attachment while preserving gramicidin channel functionality. These results confirm successful integration of biotinylated antigen into the tBLM architecture.
